# Sperm-derived centrioles establish the first embryonic microtubule-organising centres in two steps

**DOI:** 10.64898/2026.12.16.774518

**Authors:** Volodymyr Porokh, Ondřej Tomík, Veronika Kulhavá, Eliška Bláhová, Zuzana Holubcová

**Affiliations:** Department of Histology and Embryology, Faculty of Medicine, Masaryk University, Brno, Czech Republic

**Author notes:** Corresponding author: Volodymyr Porokh, Masaryk University, Faculty of Medicine Brno, Czech Republic.

## Abstract

Accurate division of the one-cell embryo is essential for healthy development, yet in humans the first mitosis is remarkably error-prone. Unlike in mice, human eggs receive sperm-derived centrioles, which must become centrosomes, the organisers of the spindle poles. How this conversion is achieved is unclear. Using live imaging of bovine one-cell embryos, which share the human mode of centriole inheritance, we show that sperm-derived centrioles are reconstituted in two steps. They first acquire microtubule-organising activity during pronuclear migration in a PLK1-dependent manner, followed by the PLK4-dependent establishment of a second MTOC before mitotic entry. The order of these events differs from the canonical somatic centrosome cycle, in which an already active centrosome is duplicated in S phase and only then matures in a PLK1-dependent manner at mitotic entry. The two MTOCs further exhibit differences in microtubule organisation and sensitivity to PLK1 inhibition, suggesting functional asymmetry. Together, our findings reveal a developmentally distinct programme of paternal centriole reconstitution that links the interphase organisation of the zygote with the establishment of its first mitotic apparatus.

## Introduction

Human embryos frequently contain cells with an incorrect number of chromosomes (Starostik et al., 2020). Many of these errors arise during the first mitotic division, contributing to embryonic mosaicism, implantation failure and early pregnancy loss (McCoy, 2017; Vázquez-Diez & FitzHarris, 2018; Currie et al., 2022; Akizawa et al., 2025). Why the first division is so error-prone remains poorly understood.

Current explanations focus on chromosome organisation and on the unusual way the first spindle forms. The two parental genomes initially occupy separate pronuclei, and during mitosis microtubule arrays form around each pronucleus before merging into one spindle (Reichmann et al., 2018; Schneider et al., 2021; Cavazza et al., 2021). In human zygotes, abnormal spindle shape and its orientation are associated with multinucleation (Ono et al., 2024; Porokh et al., 2024). Recent live imaging of human and monkey embryos further identified abnormal centrosome numbers as a major contributor to spindle defects and developmental arrest at the second cleavage (Li et al., 2026). How the microtubule-organising centres (MTOCs) that build this spindle are themselves established after fertilisation has not been determined.

In most animal cells, centrosomes serve as major MTOCs composed of centrioles and proteins of pericentriolar matrix (PCM) (Breslow & Holland, 2019; Conduit et al., 2015). In cycling somatic cells, the centrosome is rebuilt once per cell cycle in a fixed order (Fu et al., 2015). A single centriole pair duplicates at the G1/S transition, each mother templating one daughter. Newly formed daughter centrioles are not immediately functional. They acquire microtubule-organising activity and the capacity to template their own duplication only during the subsequent cell cycle. At mitotic entry, the pericentriolar material around each centriole expands, and it is this maturation step that turns a centriole pair into a spindle pole. Centriole number and microtubule-organising activity are therefore set at different points in the cycle. PLK4 initiates duplication at the G1/S transition (Bettencourt-Dias et al., 2005; Habedanck et al., 2005; Hatch et al., 2010), which is coupled to the cell cycle by CDK2–cyclin E (Hinchcliffe et al., 1999; Lacey et al., 1999). PLK1 then drives pericentriolar matrix expansion and converts newly formed centrioles into centrosomes that can organise microtubules and duplicate in the next cycle (Wang et al., 2011; Novak et al., 2016). Thus, centriole-to-centrosome conversion is tightly coupled to mitotic entry.

During oogenesis the egg eliminates its centrioles, organising the meiotic spindle from acentriolar MTOCs in mice (Schuh & Ellenberg, 2007) or from the chromosomes in humans (Holubcová et al., 2015). Mouse sperm also lose their centrioles, so early mouse embryos divide without centrioles until centrioles form de novo around the blastocyst stage (Manandhar et al., 1998; Courtois et al., 2012). In humans and cattle, the sperm instead contributes two centrioles, a canonical proximal centriole and an atypical distal centriole (Fishman et al., 2018; Uzbekov et al., 2023). Shortly after fertilisation, paternal centrioles organise a sperm aster that drives pronuclear migration and apposition (Navara et al., 1994; Simerly et al., 1995; Tesařík & Mendoza-Tesarik, 2025). The embryo must therefore convert these inherited structures into a pair of functional centrosomes within a single cell cycle. Because most mechanistic studies of early embryonic mitosis have been conducted in mice, it remains unclear how sperm-derived centrioles acquire microtubule-organising activity after fertilisation, how they give rise to two MTOCs and whether these events represent distinct processes.

To address this, we used live imaging of bovine zygotes, to follow the reconstitution of paternal centrioles after fertilisation. We found that paternal centriole reconstitution proceeds through two separable steps. Sperm-derived centrioles first acquired microtubule-organising activity and then gave rise to two MTOCs by mitotic entry. PLK1 inhibition impaired MTOC formation, reduced microtubule signal, and reduced astral microtubule growth at the pole opposite the sperm tail. PLK4 inhibition restricted embryos to a single MTOC, consistent with a requirement for second-MTOC formation. Thus, the zygote reverses the conventional order of centrosome establishment. The PLK1-dependent acquisition of microtubule-organising activity precedes, rather than follows, the PLK4-dependent emergence of a second MTOC.

## Results

### Sperm-derived centrioles give rise to two MTOCs before the first mitosis

How sperm-derived centrioles become microtubule-organising centres (MTOCs) has been inferred mainly from fixed samples (Navara et al., 1994; Uzbekov et al., 2023), which cannot resolve the order or timing of events within a single cell cycle. Because human zygotes are difficult to study experimentally, we turned to the bovine zygote, which inherits its centrioles in the same way. We labelled microtubules with mRNA for MAP4-MTBD–mNeonGreen and chromatin with H2B–mScarlet-I and imaged zygotes from 12 hours post-insemination (hpi) until nuclear envelope breakdown (NEBD) (Fig. 1a). At this time pronuclei were absent or newly formed, and imaging covered the pronuclear period in full. In all zygotes analysed, microtubule nucleation activity was concentrated into a single MTOC formed next to the male pronucleus at the base of the sperm tail (Fig. 1a). A second MTOC subsequently emerged adjacent to the first and progressively separated from it (Fig. 1a,b). We refer to these as the sperm-tail (ST) and non sperm tail (nST) MTOCs. By 3 h before NEBD, 93% of zygotes (14 of 15) had two separated MTOCs (Fig. 1c). The nST MTOC then moved to the opposite side of the pronuclear interface.

**Figure 1.**
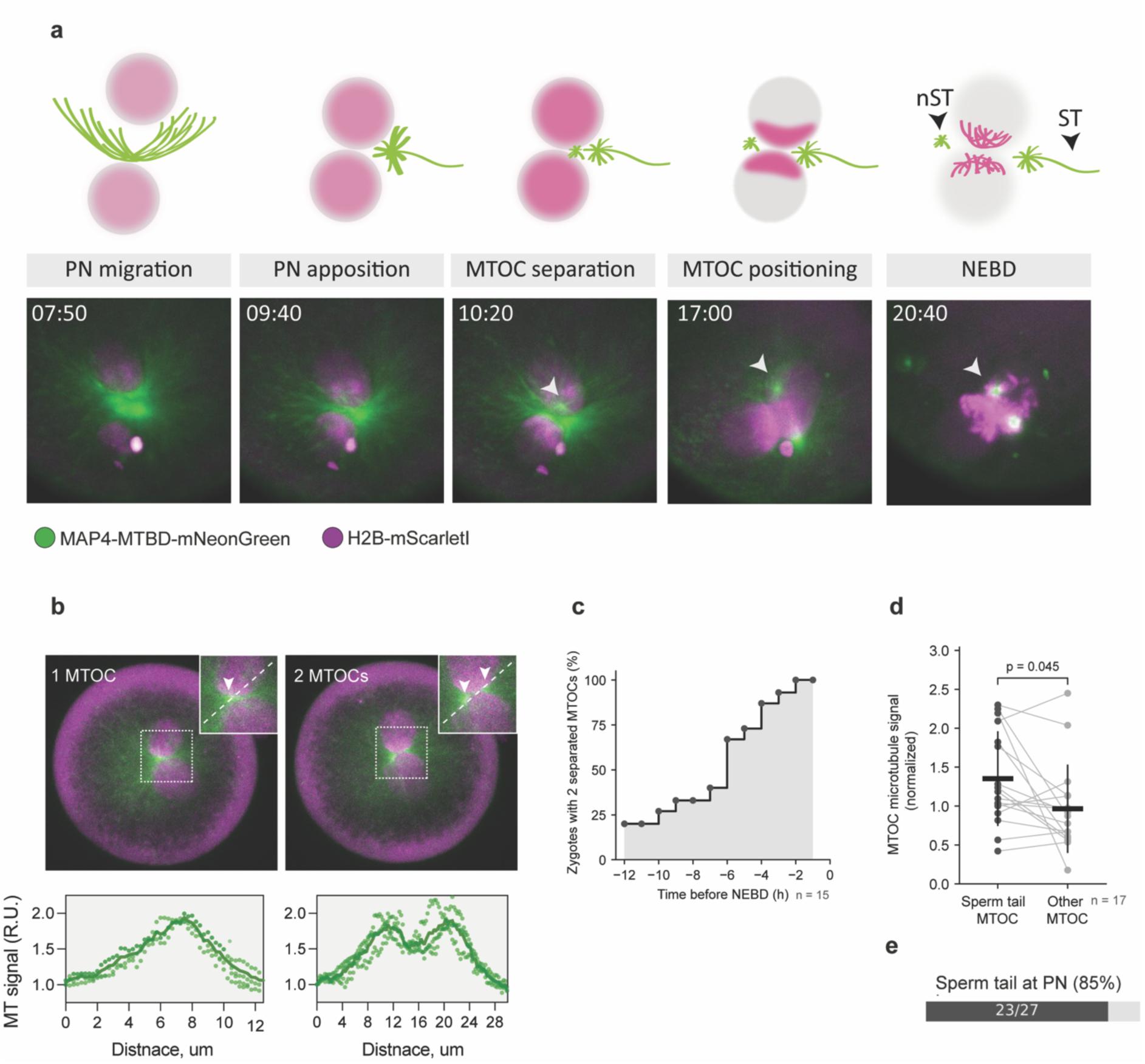
Sperm-derived centrioles give rise to two MTOCs before the first mitosis in bovine zygotes. **a**, Top, schematic of microtubule reorganisation around the pronuclei (PNs) from PN migration to nuclear envelope breakdown (NEBD). Bottom, stills from live imaging of a bovine zygote expressing MAP4-MTBD–mNeonGreen (microtubules, green) and H2B–mScarlet-I (chromatin, magenta). Time, h:min before NEBD. Arrowheads mark the second MTOC. **b**, Representative stills of zygotes with one MTOC (left) and two separated MTOCs (right). Insets show the boxed regions enlarged; dashed lines mark the line scans plotted below. Microtubule signal in relative units (R.U.); points show raw values and lines show average. **c**, Cumulative percentage of zygotes with two separated MTOCs relative to NEBD. The dashed line marks 3 h before NEBD, by which point 93% of zygotes had two MTOCs. N = 15 zygotes. **d**, Microtubule signal at the MTOC associated with the sperm tail and at the second MTOC, normalised to cytoplasm value. Lines connect MTOCs of the same zygote; bars show mean ± [s.d.]. n = 17 zygotes; Statistical test: two-sided paired t-test. **e**, Proportion of zygotes in which the sperm tail was located at the PN interface.

We noticed that the two MTOCs did not look identical. Paired measurements of the two MTOCs within individual zygotes revealed higher microtubule-associated fluorescence at the ST MTOC than at the nST MTOC (Fig. 1d; n = 17 zygotes, p = 0.045). The sperm tail remained associated with the pronuclei in 23 of 27 zygotes (Fig. 1e).

Together, these observations show that the embryo does not inherit fully functional centrosomes. Instead, it progressively establishes microtubule-organising activity from the paternal centrioles before the establishment of the second MTOC. Because this sequence is completed within hours after fertilisation, we next asked whether mRNAs encoding centrosome components are present in the egg and associated with polysomes at the time of fertilisation.

### mRNAs encoding centrosome components are present in the egg and found on polysomes

In human and bovine embryos, the first divisions take place before major embryonic genome activation (4-8-cell stage in humans, 8-16-cell stage in cattle) (Cañón-Beltrán et al., 2021; Jukam et al., 2017). Centrosome reconstitution in the zygote must therefore draw on maternal protein or maternal mRNA. To determine which centrosome mRNAs are available, we reanalysed a public bovine polysome-profiling dataset (Zhu et al., 2022) for 58 centrosome-associated genes in germinal vesicle (GV) oocytes, metaphase II (MII) eggs and 2-cell embryos (Fig. 2a,b; Supplementary Table 1).

**Figure 2.**
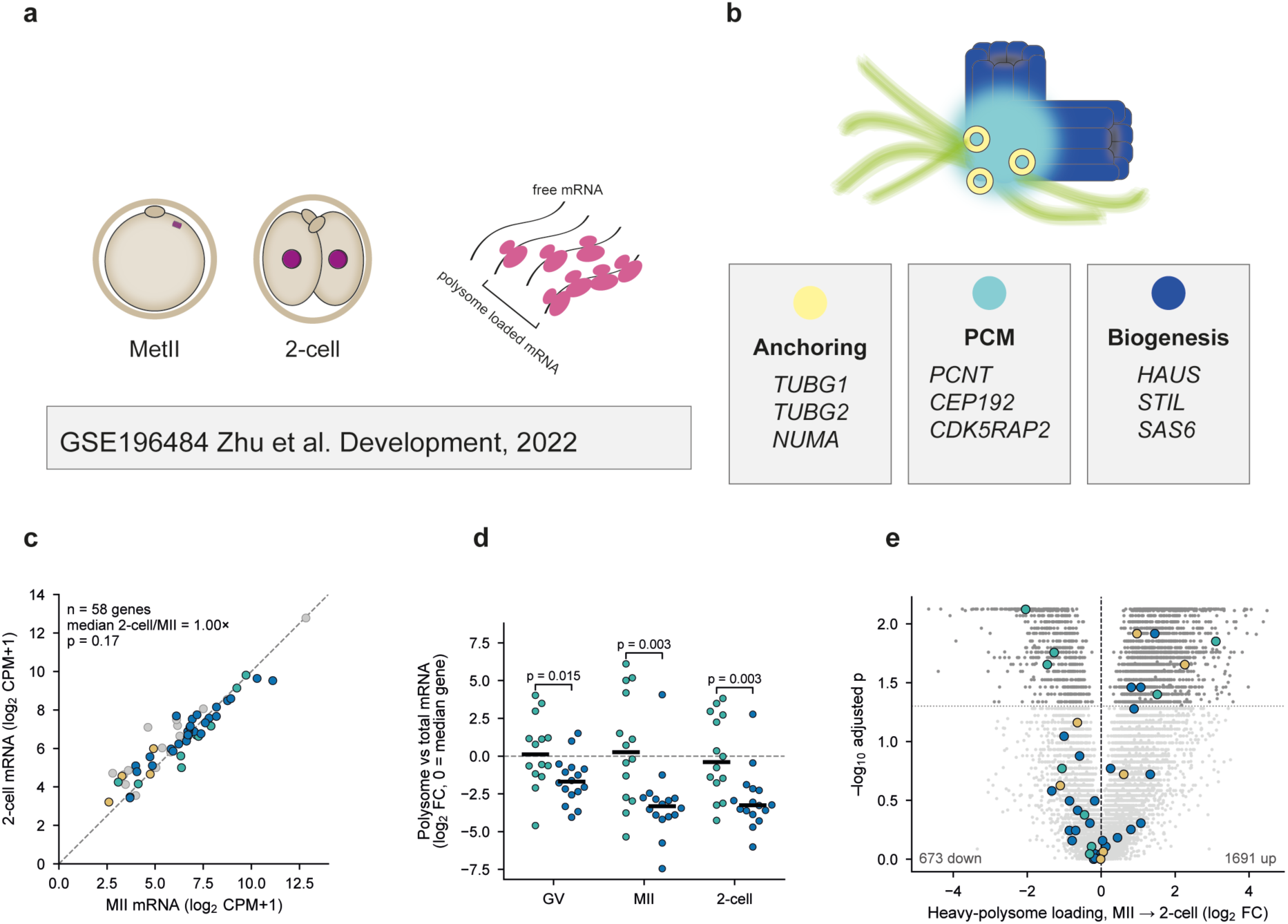
Polysome association of centrosome-component mRNAs during the oocyte-to-embryo transition. **a**, Schematic of the reanalysed bovine polysome-profiling dataset (GSE196484; Zhu et al., 2022), covering germinal vesicle (GV) oocytes, metaphase II (MII) eggs and 2-cell embryos. mRNAs were separated into free and polysome-associated fractions by sucrose-gradient fractionation. **b**, Schematic of the centrosome and the gene groups analysed: microtubule anchoring (yellow; *TUBG1*, *TUBG2*, *NUMA1*), pericentriolar material (teal; *PCNT*, *CEP192*, *CDK5RAP2*) and centriole biogenesis (blue; *STIL*, *SASS6*, …). **c**, Total mRNA levels of centrosome genes in MII eggs and 2-cell embryos (log₂ CPM+1). Dashed line, y = x. n = 58 genes; median 2-cell/MII ratio, 1.00; p = 0.17, two-sided Wilcoxon signed-rank test. **d**, Polysome-associated mRNA (fractions F8–F10) relative to total mRNA from separately prepared libraries, for MTOC-activation (teal) and centriole-biogenesis (blue) genes at each stage. Values are log₂ fold changes centred on the median gene (0). Bars, median; Statisticl test : two-sided Mann–Whitney test. **e**, Change in heavy-polysome loading between MII and 2-cell stages for all detected transcripts (grey; 673 decreased, 1,691 increased) with centrosome genes coloured as in b. Dotted line, adjusted p = 0.05.

Total mRNA levels of these 58 genes did not change between MII and 2-cell stages (median ratio, 1.00; paired Wilcoxon test, p = 0.17; Fig. 2c). Relative to total mRNA, centriole-biogenesis transcripts were under-represented in polysome fractions compared with MTOC-activation transcripts at GV (p = 0.015), MII (p = 0.003) and 2-cell (p = 0.003) stages (Fig. 2d).

Between the MII and 2-cell stages, centrosome-associated transcripts showed divergent changes in heavy-polysome loading (Fig. 2e). Because polysome and total libraries came from different samples, this difference reflects relative representation rather than translational efficiency.

These snapshots show that mRNAs for both steps are present and found on polysomes, but they cannot resolve when each protein becomes active in the zygote. To determine how the two steps are controlled, we turned to the kinases that were previously described to be involved in PCM recruitment and duplication, PLK1 (Lee & Rhee, 2011) and PLK4 (Dehring et al., 2013).

### PLK1 activity is required for MTOC formation, from the paternal centrioles

PLK1 drives centrosome maturation at the G2/M transition in somatic cells (Lane & Nigg, 1996; Joukov et al., 2014), yet the paternal centrioles organise microtubules within hours of fertilisation, long before mitosis (Fig. 1). We asked whether this microtubule nucleating activity depends on PLK1. Zygotes were treated with the PLK1 inhibitor BI6727 (volasertib, 250 nM) from 12 hpi, so that the inhibitor was present throughout the period in which the MTOCs form, and imaged until NEBD (Fig. 3a).

**Figure 3.**
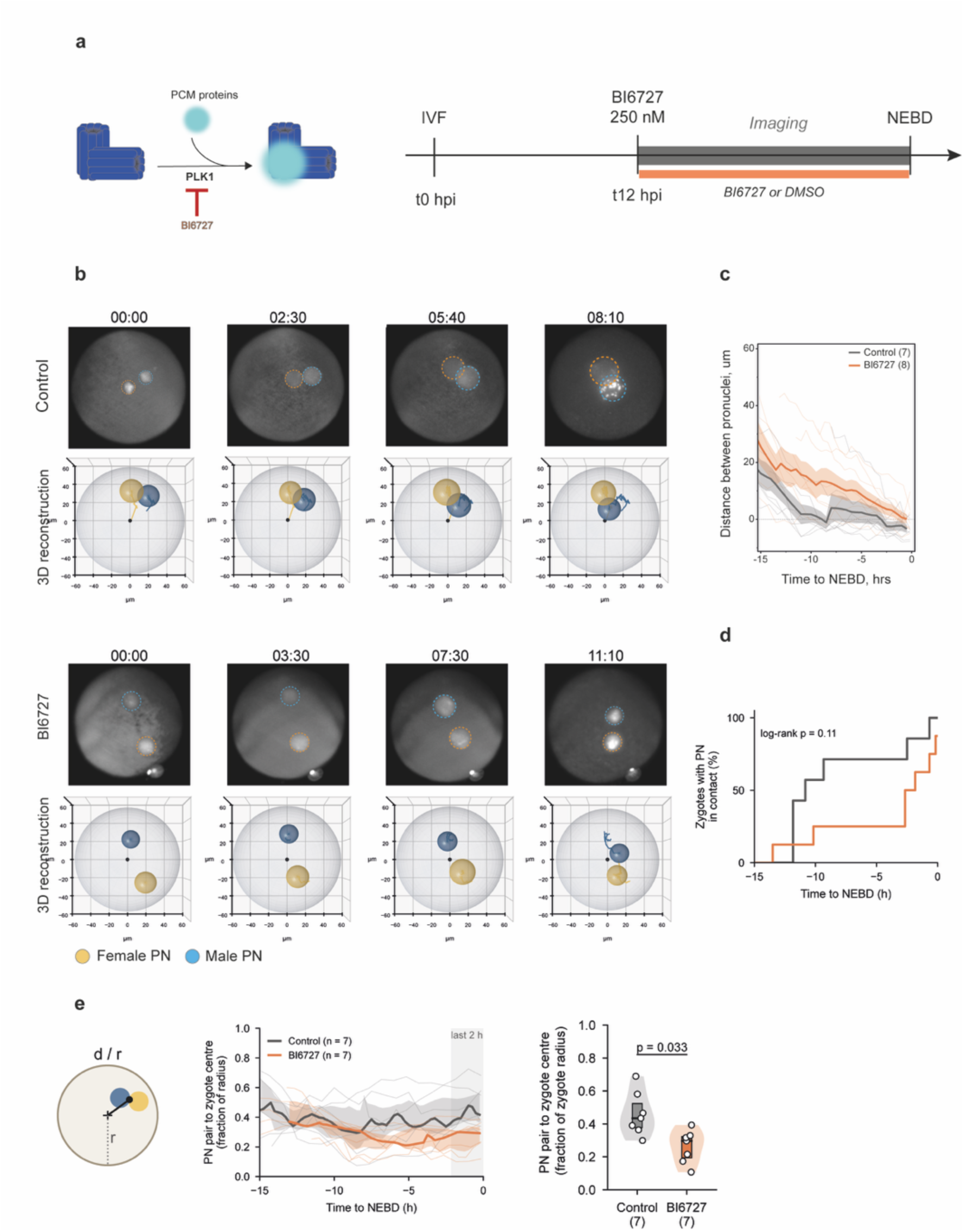
PLK1 inhibition alters pronuclear migration in bovine zygotes. **a**, Left, schematic of PLK1-dependent recruitment of pericentriolar material (PCM) to the centriole, and its inhibition by BI6727 (volasertib). Right, experimental timeline: zygotes were treated with 250 nM BI6727 or DMSO from 12 h post-insemination (hpi) and imaged until nuclear envelope breakdown (NEBD). **b**, Stills from live imaging of control (top) and BI6727-treated (bottom) zygotes showing DNA, with the corresponding 3D reconstructions of pronuclear (PN) positions and trajectories below. Yellow, female PN; blue, male PN. Time, h:min from the start of imaging. **c**, Distance between pronuclei relative to NEBD. Thin lines, individual zygotes; thick lines and shading, mean ± SEM. n = 7 control and 8 BI6727-treated zygotes. **d**, Cumulative percentage of zygotes with pronuclei in contact, relative to NEBD. p = 0.11, log-rank test. **e**, Left, schematic of the measurement: the distance (d) between the midpoint of the PN pair and the zygote centre, normalised to the zygote radius (r). Centre, d/r over time relative to NEBD; thin lines, individual zygotes; thick lines and shading, mean ± SEM. Right, mean d/r during the last 2 h before NEBD Statistical test: two-sided Mann– Whitney test.

PLK1 inhibition disrupted microtubule organisation in the zygote and altered pronuclear positioning. Pronuclei in BI6727-treated zygotes tended to remain further apart (Fig. 3b,c) and to come into contact later than in controls, although this difference was not significant (Fig. 3d; n = 7 control and 8 BI6727-treated zygotes; log-rank test, p = 0.11). Additionally, the final position of the PNs was altered. In the last 2 h before NEBD, the pronuclear pair lay closer to the zygote centre (Fig. 3e; p = 0.033). Given the role of the sperm aster in pronuclear migration, we next examined whether PLK1 inhibition impaired MTOC formation.

PLK1 inhibition also impaired microtubule organision in a single focus. Before NEBD, 19 of 23 control zygotes had two MTOCs, compared with 8 of 31 BI6727-treated zygotes. From BI6727-treated zygotes 13 had one MTOC and 10 had none (Fig. 4a,b; p < 0.0001). The microtubule signal at the remaining MTOCs was also reduced (Fig. 4c; p = 0.007). Together, these findings indicate that PLK1 activity contributes to the efficient establishment of microtubule-organising activity from paternal centrioles.

**Figure 4.**
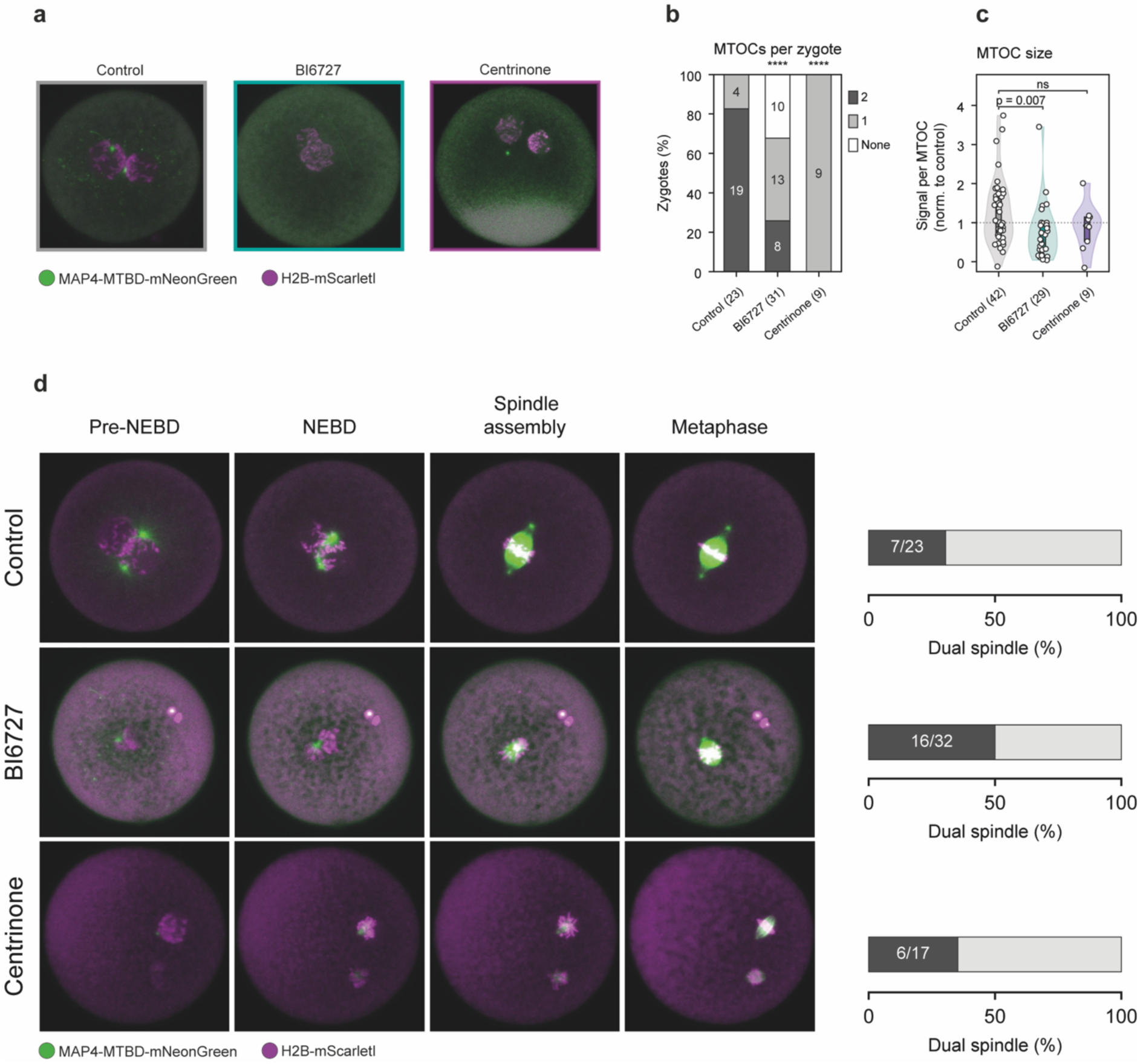
PLK1 and PLK4 are required for sequential steps of MTOC formation in bovine zygotes. **a**, Representative stills of control, BI6727-treated (PLK1 inhibition) and centrinone-treated (PLK4 inhibition) zygotes before NEBD, expressing MAP4-MTBD–mNeonGreen (microtubules, green) and H2B–mScarlet-I (chromatin, magenta). BI6727 was used as in Fig. 3a; centrinone was added at 1 µM during IVF and throughout the first cell cycle. **b**, Number of MTOCs per zygote before NEBD. Numbers within bars indicate zygotes. n = 23 control, 31 BI6727 and 9 centrinone zygotes. Statistical test: two-sided Fisher’s exact test. **c**, Microtubule signal per MTOC, normalised to the control mean. Points, individual MTOCs (n = 42 control, 29 BI6727, 9 centrinone) from the zygotes in b. Statistical test: two-sided Mann–Whitney **d**, Stills from live imaging of the first mitotic division in control, BI6727-treated and centrinone-treated zygotes. Right, percentage of zygotes with a persistent dual-spindle phenotype (control 7/23, BI6727 16/32, centrinone 6/17). Statistical test: Pairwise Fisher’s exact tests;

### PLK4 activity is required for the formation of a second MTOC

We next asked whether formation of the second MTOC depends on PLK4, which initiates centriole duplication in somatic cells (Fu et al., 2015; Habedanck et al., 2005). We treated zygotes with the selective PLK4 inhibitor centrinone during the fertilisation and the first cell cycle. All centrinone-treated zygotes had a single MTOC before NEBD (9 of 9), compared with 4 of 23 controls. The remaining 19 out 23 zygotes displayed two MTOCs (Fig. 4a,b; p < 0.0001). The microtubule signal at the remaining MTOC did not differ significantly from that in controls (Fig. 4c). The effects of PLK4 inhibition differed from those of PLK1 inhibition. Whereas PLK1 inhibition reduced both the number of MTOCs and the microtubule signal at those that remained, PLK4 inhibition prevented the emergence of a second MTOC without detectably impairing the activity of the first (Fig. 4b,c). Thus, the formation of the first and second MTOCs depends on different Polo-like kinases.

Bovine zygotes were reported to the two parental genomes initially assemble separate spindles that tend to unify before anaphase (Schneider et al., 2021). Given that both PLK1 and PLK4 inhibition impaired the establishment of two MTOCs, we next asked whether these treatments affected the unification of parental spindles. Following these zygotes into mitosis showed that a single MTOC was still sufficient for bipolar spindle assembly (Fig. 4d). Persistent dual spindles, defined as two microtubule arrays each associated with one parental chromosome set that remained separate until anaphase onset, occurred in 7 of 23 control. The frequency of persistent dual spindles was higher in BI6727-treated zygotes (16 of 31), although the difference across the three groups did not reach statistical significance (Fig. 4d; Fisher’s exact test, p = 0.17). Thus, the establishment of two MTOCs before mitotic entry is not a prerequisite for bipolar spindle assembly.

### PLK1 inhibition reduces astral microtubules at the non-sperm-tail pole in first mitosis

Although the two embryonic MTOCs acquire microtubule-organising activity at different times during pronuclear migration, they ultimately occupy opposite poles of the first mitotic spindle. We therefore asked whether their distinct developmental histories translate into differences in microtubule organisation during mitosis. Following anaphase onset, astral microtubules extending from both spindle poles became increasingly prominent (Fig. 5a), allowing us to examine microtubule organisation at each pole independently. We tracked individual spindle poles and quantified astral microtubule signal in a sum projection of seven z-slices centred on each pole, relative to the surrounding cytoplasm. This allowed us to follow astral microtubule organisation at the sperm-tail (ST) and non-sperm-tail (nST) poles from 10 min before to 30 min after anaphase onset (Fig. 5b).

**Figure 5.**
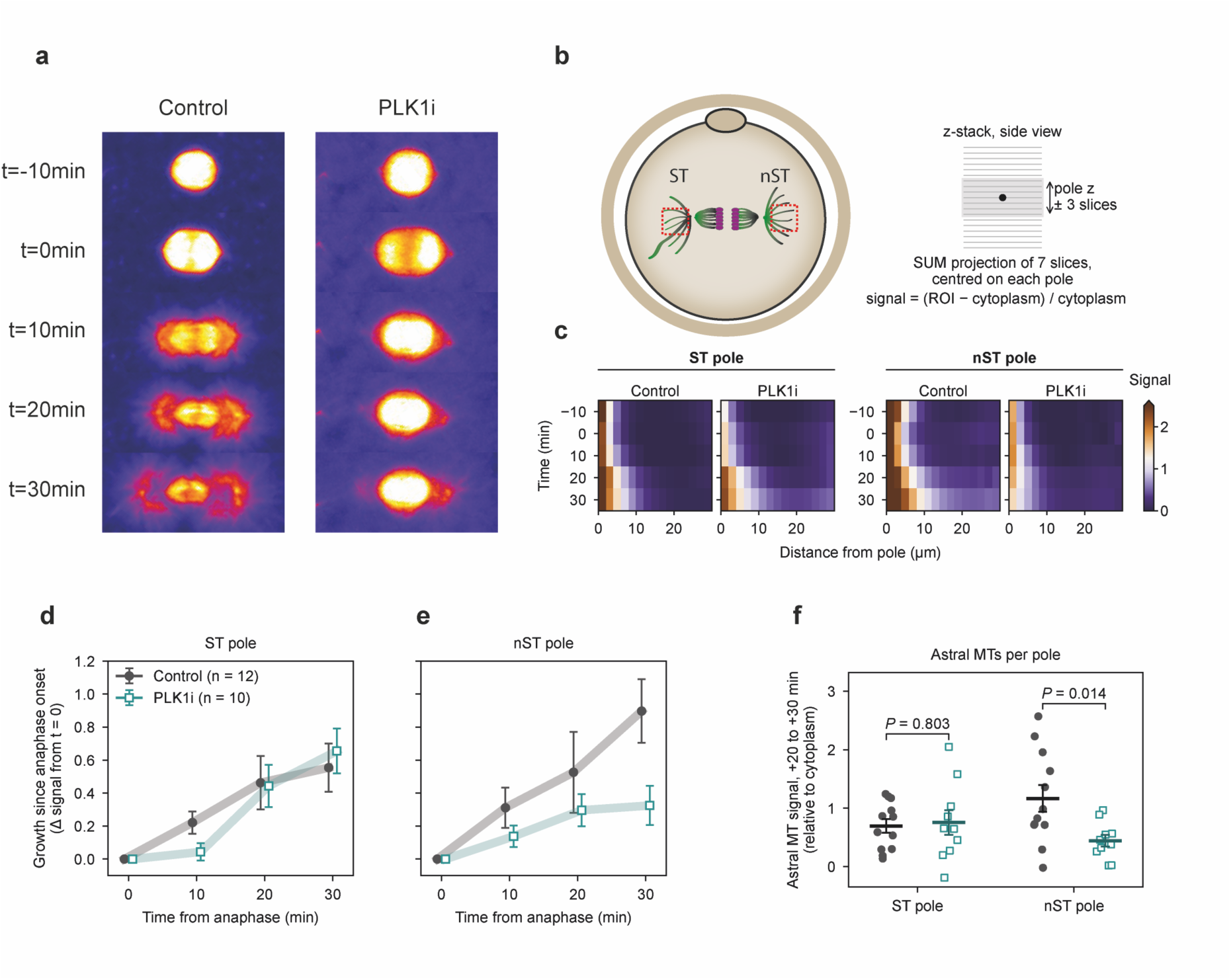
PLK1 activity is required for astral microtubule growth at the second pole during the first mitosis. **a**, Representative stills of microtubules (MAP4-MTBD–mNeonGreen, fire look-up table) in control and BI6727-treated zygotes from 10 min before to 30 min after anaphase onset (t = 0). **b**, Left, schematic of the spindle showing the pole associated with the sperm tail (ST) and the opposite pole (nST); red boxes mark the regions analysed. Right, quantification: sum projection of 7 z-slices centred on each pole (pole z ± 3 slices); signal = (ROI − cytoplasm)/cytoplasm. **c**, Mean microtubule signal as a function of distance from the pole over time, for ST and nST poles in control and BI6727-treated zygotes. **d, e**, Increase in astral microtubule signal after anaphase onset (Δ signal from t = 0) at the ST pole (d) and the nST pole (e). Mean ± SEM; n = 12 control and 10 BI6727-treated zygotes. **f**, Mean astral microtubule signal between 20 and 30 min after anaphase onset at each pole. Points, individual zygotes; bars, mean ± SEM. Staistical test: two-sided Mann–Whitney test.

In control zygotes, astral microtubules grew from both spindle poles as anaphase progressed, with broadly comparable microtubule signals at the ST and nST poles (Fig. 5c– e). This suggests that initial assymetry between two MTOCs became resolved during the mitosis.

We next asked whether this apparent symmetry was maintained following PLK1 inhibition, which impaired the establishment of embryonic MTOCs (Fig. 4b,c). In BI6727-treated zygotes, astral growth at the ST pole was similar to that in controls (Fig. 5d,f; p = 0.80), whereas growth at the nST pole was markedly reduced (Fig. 5e,f; p = 0.014; n = 12 control and 10 BI6727-treated zygotes).

Given that PLK1 inhibition often prevented or weakened the second MTOC nucleating activity (Fig. 4b,c), these results suggest that reduced astral growth at the nST pole reflects a weak or absent nST MTOC. Whether this asymmetry affects spindle positioning or chromosome segregation remains to be determined.

## Discussion

Bovine and human zygotes share the challenge of reconstituting functional centrosomes from sperm-derived centrioles. Live imaging of individual bovine zygotes from pronuclear formation to NEBD allowed us to resolve the temporal sequence of paternal centriole reconstitution. We found that sper-derived centrioles acquire microtubule-organising activity before giving rise to two distinct MTOCs. The order of these events differs from the canonical somatic centrosome cycle, in which centriole duplication precedes mitotic centrosome maturation. This sequence may allow the zygote to organise microtubules for pronuclear migration before establishing the two MTOCs of the first mitotic spindle. (Fig. 6).

**Figure 6.**
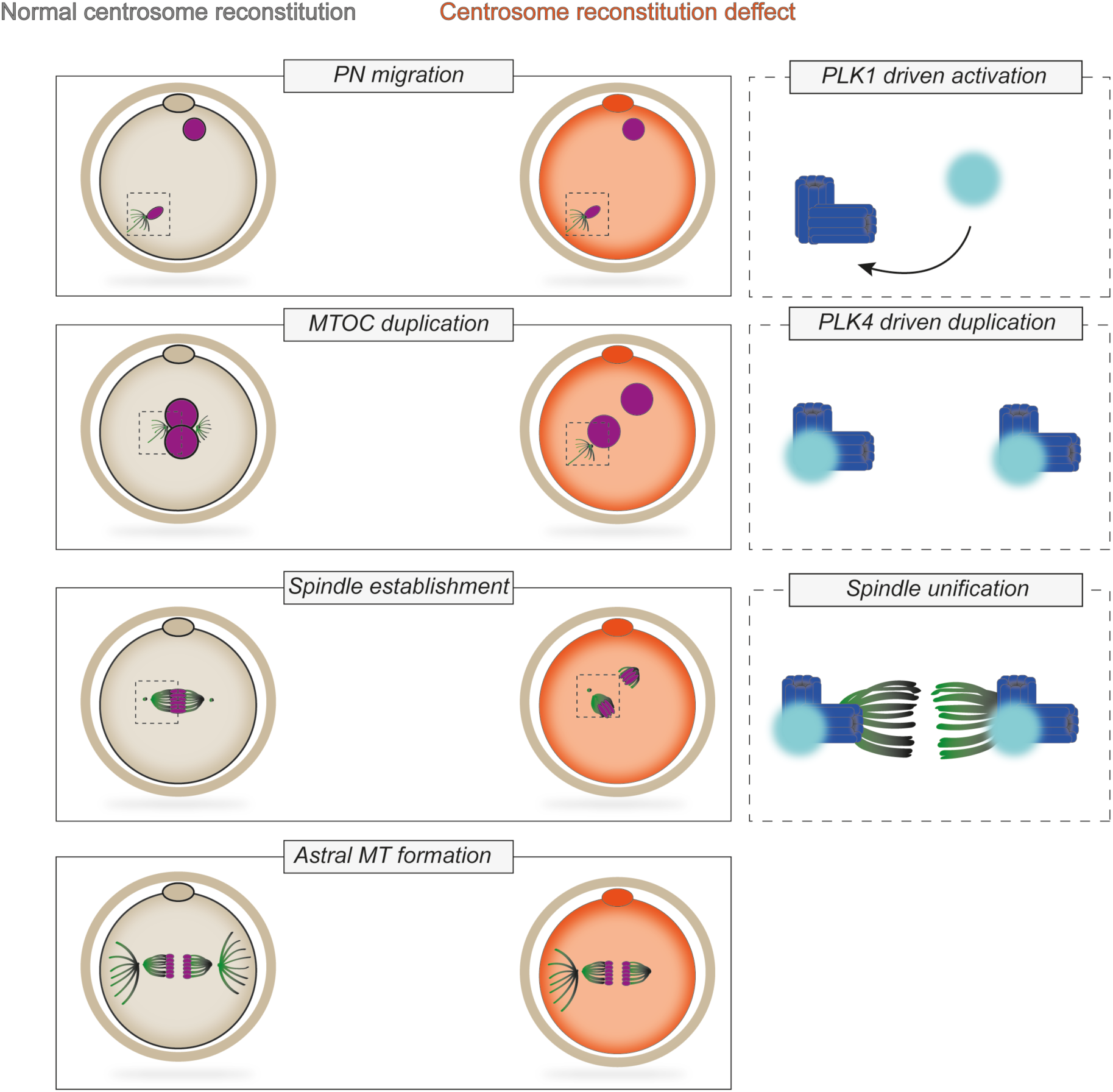
Model of stepwise reconstitution of paternal centrioles in the bovine zygote. Left, organisation of pronuclei (PNs, magenta), microtubules (green) and MTOCs during the first cell cycle in control zygotes and after inhibition of PLK1 or PLK4. Right, proposed steps of centrosome reconstitution: PLK1-dependent recruitment of pericentriolar material (cyan) activates the sperm-derived centriole (blue) as an MTOC; PLK4 activity is then required for the formation of a second MTOC. PLK1 inhibition impairs MTOC formation and reduces astral microtubules at the pole opposite the sperm tail; PLK4 inhibition restricts the zygote to a single MTOC. Solid boxes, observed; dashed boxes, proposed.

Our findings identify PLK1 as a regulator of the initial acquisition of microtubule-organising activity by paternal centrioles. This role is particularly notable because it precedes the mitotic centrosome maturation with which PLK1 is commonly associated in somatic cells. In cattle and humans, paternal centrioles organise a sperm aster that contributes to pronuclear migration and apposition (Meaders et al., 2020; Navara et al., 1994; Simerly et al., 1995). The altered pronuclear positioning observed upon PLK1 inhibition is consistent with a role of PLK1 in establishing this interphase microtubule network. Interestingly, PLK1 and its homologues exert distinct and sometimes opposing effects on centriole function during the oocyte-to-embryo transition. In *Drosophila* oocytes, Polo kinase is downregulated to promote the elimination of maternal centrioles (Pimenta-Marques et al., 2016), whereas in *C. elegans*, PLK-1 suppresses sperm centriole maturation until female meiosis is complete (McNally et al., 2012; Narula & Wignall, 2025). These observations suggest that the developmental regulation of centriole activity by Polo kinases is important not only for establishing functional centrosomes but also for controlling when they become active.

Our findings further suggest that the two MTOCs established during paternal centriole reconstitution are functionally asymmetric. Although the nST MTOC exhibited lower microtubule-associated fluorescence before NEBD, it organised a robust astral microtubule network during mitosis. However, astral microtubule organisation at the nST pole was particularly sensitive to PLK1 inhibition. This implies that the functional asymmetry between the two MTOCs persists into mitosis, manifesting as a differential sensitivity to perturbation rather than an inherent difference in their capacity to organise astral microtubules. Such asymmetry may arise from differences in centriole composition, PCM recruitment or the regulation of microtubule nucleation and stability. Human sperm carry a proximal centriole and an atypical distal centriole (Fishman et al., 2018), and structurally distinct sperm centrioles are also found in *Drosophila* (Blachon et al., 2014; Avidor-Reiss et al., 2015). Functional asymmetry between centrosomes has also been described in early zebrafish embryos, where mitotic centrosomes differ in size despite similar centrin content, and this asymmetry depends on PLK1 and PLK4 activity (Rathbun et al., 2020). Whether the second MTOC in bovine zygotes arises through centriole duplication or activation of the atypical distal centriole, and whether its origin contributes to its sensitivity to PLK1 inhibition, remain open questions.

Irrespective of the structural origin of the second MTOC, our findings indicate that its establishment requires PLK4 activity. Recent live imaging of human and monkey embryos revealed that excessive PLK4 activity leads to centriole overduplication and spindle defects at the second cleavage (Li et al., 2026). Together, these findings suggest that both insufficient and excessive PLK4 activity can compromise the establishment of the embryonic centrosomal system. Defects arising during paternal centriole reconstitution may therefore have consequences beyond the first mitosis, compromising centrosome organisation during subsequent embryonic divisions.

We show that a single MTOC was sufficient for bipolar spindle assembly, consistent with the ability of bovine zygotes to assemble dual spindles independently of centrosomes (Schneider et al., 2021). Rather than being essential for spindle bipolarity, paternal centriole reconstitution may contribute to the spatial organisation and coordination of the parental spindles. Although the increased frequency of persistent dual spindles upon PLK1 inhibition is consistent with this possibility, whether MTOC number and activity influence the coordination of parental spindles and the fidelity of chromosome segregation remains to be determined.

To become functional centrosomes, sperm-derived centrioles must recruit components supplied by the egg. The human sperm basal body carries centrosomal proteins (Amargant et al., 2021), but robust microtubule organisation requires PCM supplied by the egg (Schatten, 1994). In our analysis mRNAs encoding both MTOC-activation and centriole-biogenesis components were present in the egg, retained after fertilisation and associated with polysomes. Centriole-biogenesis transcripts were, however, under-represented in the polysome gradient relative to total mRNA, which may reflect a stored pool outside polysomes, for example in RNA granules, or technical differences between libraries. Whether such a pool contributes to the timing of centriole biogenesis will require direct measurement of translation in zygotes.

Taken together, our findings support a model in which paternal centriole reconstitution proceeds through a PLK1-dependent acquisition of microtubule-organising activity followed by the PLK4-dependent emergence of a second MTOC (Fig. 6). Perturbation of this sequence may affect pronuclear positioning, the coordination of parental spindles and the organisation of astral microtubules. Paternal centriole reconstitution thus links the interphase organisation of the zygote with the establishment of its first mitotic apparatus.

## Materials and Methods

### Bovine oocyte collection and in vitro maturation

Bovine ovaries were collected from a local slaughterhouse and transported to the laboratory withing a few hours after collection. Cows were slaughtered for the purpose of edible meat production and therefore did not undergo any experimental intervention. Cumulus–oocyte complexes (COCs) were recovered from follicles by slincing the ovarian cortex in the TCM199 medium supplemented with 5% FBS, 0.1IU/mL heparin and 20mM HEPES. COCs surrounded by multiple compact layers of cumulus cells and containing homogeneous ooplasm were selected for in vitro maturation.

Selected COCs were matured in H-IVM medium (Stroebech Media) for 24 h at 38.8°C in a humidified atmosphere containing 5% CO₂. Following maturation, cumulus cells were removed by vortexing in TCM199-HEPES medium containing 300ug/mL of hylauronidase. Mature oocytes displaying a first polar body were selected for fertilisation.

### In vitro fertilisation and embryo culture

For in vitro fertilisation, matured bovine oocytes were inseminated with frozen–thawed semen. Sperm was thawed in water bath for 1 min and separated using 80/40 gradient (PureSperm). After centrifugation at 300g for 10 minutes the pellet was resuspended in the sperm wash medium and centrifuged again at 300g for 5 minutes. Sperm concentration was adjusted to 10 mln sperm/mL, and oocytes were co-incubated with sperm for 12h under standard fertilisation conditions (Stroebech IVF medium 38.8°C, 5% CO₂). Following fertilisation, presumptive zygotes were cultured in IVC medium (Stroebech Media) at 38.8°C in a humidified atmosphere containing 5% CO₂.

### Pharmacological inhibition of PLK1 and PLK4

To inhibit PLK1 activity, bovine zygotes were treated with the PLK1 inhibitor BI6757 at 250nM immediately after IVF. Control embryos were exposed to the corresponding vehicle under otherwise identical conditions.

To inhibit PLK4-dependent centriole duplication, bovine oocytes were treated with centrinone at 1uM beginning at insemination and maintained through fertilisation and first embryonic cell cycle. Vehicle-treated embryos served as controls.

For all inhibitor experiments, embryos were transferred to inhibitor-containing or control medium at the indicated developmental time points and maintained under identical culture conditions. The timing and duration of treatment were selected to encompass the period of paternal centriole reconstitution and the first embryonic cell cycle.

### Live-cell imaging

Live-cell imaging experiments were performed using Zeiss LSM800 microscope equipped with 40X water objective NA1.2 and an environmental chamber maintained at 38.8°C with 5% CO_2_. The imaging setup was adjusted to minimise phototoxicity. mNeonGreen was excited with a 488 nm laser, mScarletI was excited with 504 nm laser. Presumptive zygotes were stripped from loosely attached sperm by vortexing for 3 minutes, washed in culture medium and put in the imaging dish containing 20 μL drop of IVF medium under mineral oil overlay. To improve the optical properties of bovine eggs, zygotes were centrifuged for 3 minutes at 9000g to remove cytoplasmic lipid droplets. When the whole volume of the zygote was imaged, 15-30 z-stacks with a z-step of 3 μm were acquired every 10 minutes. No tracking software was used, as zygotes did not move substantially.

For experiments involving imaging presentef in Fiugre 1 and 3 lightsheet microscope was used. Zygotes were imaged in 300uL of IVC medium in a multi-well sample holder with four compartments (Viventis Microscopy Sàrl). Images were acquired with Leica Viventis Deep (Leica) equipped with an environmental incubator box and a 25X 1.1 NA water-dipping objective. mScarletI was excited with a 561-nm laser line and detected using a triple bandpass 488/561/638-nm emission filter. mNeonGreen was excited with a 488-nm laser line and detected using a dual bandpass 488/561 emission filter.

### Generation and expression of fluorescent reporters

For live imaging of microtubules, bovine oocytes were microinjected with mRNA encoding mNeonGreen-MAP4-MTBD at a concentration of 75 ng/µL. Sequence for MAP4-MTBD was subcloned from pGEMHE-miRFP-MAP4-MTBD (gift from Melina Schuh; Addgene plasmid # 171487; sequence for mNeonGreen was subcloned from EB3-mNeonGreen (gift from Dorus Gadella; Addgene plasmid #98881). Sequences were amplified by PCR and inserted into pGEMHE vector using InFusion kit (TakaraBio). After the sequence was confirmed through Sanger sequencing the mRNA was synthesized from linearized template DNA using HiScribe T7 ARCA mRNA Kit (NEB # E2065S) following the manufacturer’s protocol. In vitro transcribed mRNA was purified as previously described (Clift et al., 2018).

Microinjection was performed on Nikon Eclipse Ti2 microscope equiped with Eppendorf microinjectors as previously described (Douglas Kline, 2008). Following injection, oocytes were allowed to recover before fertilisation and imaging.

### Image analysis

Images were analysed in Fiji using custom macros, with identical processing parameters across conditions. MTOCs were identified as foci of MAP4-MTBD–mNeonGreen signal from which microtubules radiated. The MTOC at the base of the sperm tail was designated the sperm-tail (ST) MTOC and the other the non-sperm-tail (nST) MTOC. Two MTOCs were scored as separated when a line profile through both foci showed two distinct intensity peaks, and the time of separation was recorded relative to NEBD. The number of MTOCs per zygote was scored at the last time point before NEBD. To quantify MTOC microtubule signal, MAP4-MTBD images were sum-projected over the z-sections containing the MTOC (5 sections at 2 µm for light-sheet, 3 sections at 3 µm for confocal imaging; ∼10 µm in depth). After subtraction of camera background (measured outside the zygote), the signal above local cytoplasm was integrated within a 5-µm radius of each MTOC. The local cytoplasm level was the mean intensity in a ring 10–15 µm from the MTOC centre. Signal is expressed in µm² of cytoplasm-equivalent intensity.

For pronuclear tracking, the outlines of both pronuclei and of the zygote were drawn at each time point using H2B–mScarlet-I, and their centres were used to calculate the distance between pronuclei. For astral microtubules, anaphase onset (t = 0) was defined as the first frame with separated sister chromatids. For each spindle pole, a sum projection of 7 z-sections centred on that pole (the pole’s plane ± 3 sections) was generated. Astral signal was measured in a 15 × 15 µm ROI centred 10 µm from the pole along the spindle axis, on the side facing away from the other pole. It was expressed as (ROI − cytoplasm)/cytoplasm. The cytoplasm value was the median of equally sized ROIs in the same projection that lay ≥ 25 µm from both poles, entirely within the zygote, and within 15 µm of the measurement ROI’s distance from the zygote centre. Radial profiles were measured in the same projections along a 15-µm-wide strip extending outwards from each pole, in 2-µm bins (0–40 µm), and normalised to the same cytoplasm value. Images were acquired every 10 min, from 10 min before to 30 min after anaphase onset. Growth was calculated relative to anaphase onset (t = 0). The mean signal at 20–30 min after anaphase onset, and the rate of growth between 0 and 30 min (slope of a linear fit), were compared between conditions by a permutation test of the difference in means (5,000 permutations).

### Polysome-profiling re-analysis of bovine oocytes and preimplantation embryos

We reanalysed the published bovine polysome-profiling and total mRNA-sequencing dataset GSE196484 (Zhu et al., 2022). The gene-level count matrix (16,706 genes) was downloaded from GEO and comprised 120 polysome-gradient libraries (ten fractions, F1 light to F10 heavy; two gradients per stage) and 18 total mRNA libraries (three replicates per stage) across six stages, of which GV oocytes, MII eggs and 2-cell embryos were analysed. No library was excluded. Counts were converted to counts per million (CPM) and averaged over gradients or replicates. Genes were analysed at a given stage if their gradient CPM was ≥ 10 and, for comparisons with total mRNA, their total CPM was ≥ 5. A curated panel of 66 centrosome-associated genes (65 present in the matrix; Supplementary Table 1) was grouped into microtubule anchoring/γ-TuRC, pericentriolar material and centriole biogenesis, with 58 genes passing filters at both MII and 2-cell stages; anchoring and PCM genes were combined as MTOC-activation genes for Fig. 2d.

To compare polysome association with total mRNA (Fig. 2d), read counts in fractions F8–F10 were compared with total mRNA counts using DESeq2 / the ratio log₂((mean CPM in F8–F10 + 1)/(total CPM + 1)) was calculated, and values were centred on the median gene at each stage. Because polysome and total libraries were prepared from different samples, this measure reports relative representation rather than translational efficiency.

Changes in heavy-polysome loading between MII and 2-cell stages (Fig. 2e) were assessed for genes with mean CPM ≥ 5 in fractions F6–F10 at either stage (9,641 genes). For each gene, CPM values in F6–F10 from both gradients were compared with a two-sided Mann–Whitney U test, and P values were adjusted with the Benjamini–Hochberg method (FDR < 0.05). Because fractions are not independent replicates, this test is descriptive. Analyses were performed in Python 3.11 (NumPy 2.4.6, pandas 2.3.3, SciPy 1.17.1, statsmodels 0.14.6, Matplotlib 3.11.0).

### Statistical analysis

Statistical analyses were performed in Python (SciPy, statsmodels, PyDESeq2). Data are presented as individual data points with median and interquartile range, or as mean ± SD or mean ± SEM, as indicated in the figure legends. The unit of replication is the zygote (one value per zygote) unless stated otherwise. Unpaired comparisons between two groups used the two-sided Mann–Whitney U test. Paired comparisons within the same zygote or gene used the Wilcoxon signed-rank test. Proportions are given with Wilson 95% confidence intervals and were compared using χ² tests across three groups and Fisher’s exact tests for pairwise comparisons. Times to pronuclear contact were compared with the log-rank test, with zygotes that had not made contact by NEBD treated as censored. Astral microtubule signal was compared using permutation tests of the difference in means. For RNA-seq data, polysome-versus-total enrichment was estimated with DESeq2 and gene groups were compared using the Mann–Whitney U test; per-gene tests were corrected with the Benjamini–Hochberg procedure. A two-sided P value < 0.05 was considered statistically significant. Exact tests, sample sizes and P values are given in the figure legends

## Acknowledgments

We thank M. Malinsky, A. Straka (MU Policka) and (Kostelecke uzeniny) for enabling this research by providing us with donated ovaries from cows slaughtered for edible meat production; S. Julinek and L. Spacil (MED MUNI) for their assistance with ovary collection and transport. We thank T. Cavazza (University of Zurich, Switzerland) for scientific discussions; S. Legartova, M. Brezak (CEITEC CELLIM facility) for discussions on live imaging. The research leading to these results received financial support from Czech Science Foundation (grant no. GA26-23780S) and funds from the Faculty of Medicine, Masaryk University (MUNI/A/1738/2024). We acknowledge the core facility CELLIM supported by the Czech-BioImaging large RI project (LM2023050 funded by MEYS CR) for their support with obtaining scientific data presented in this paper.

## Author contributions

V.P conceived and desgined the study. O.T and, E.B. performed bovine ovary collection and oocyte harvest. O.T, V.P, and E.B. performed the experiments, O.T and V.K performed the image analysis. V.P and Z.H. wrote the manuscript and supervised the study.

---

**Supplementary Table 1.**
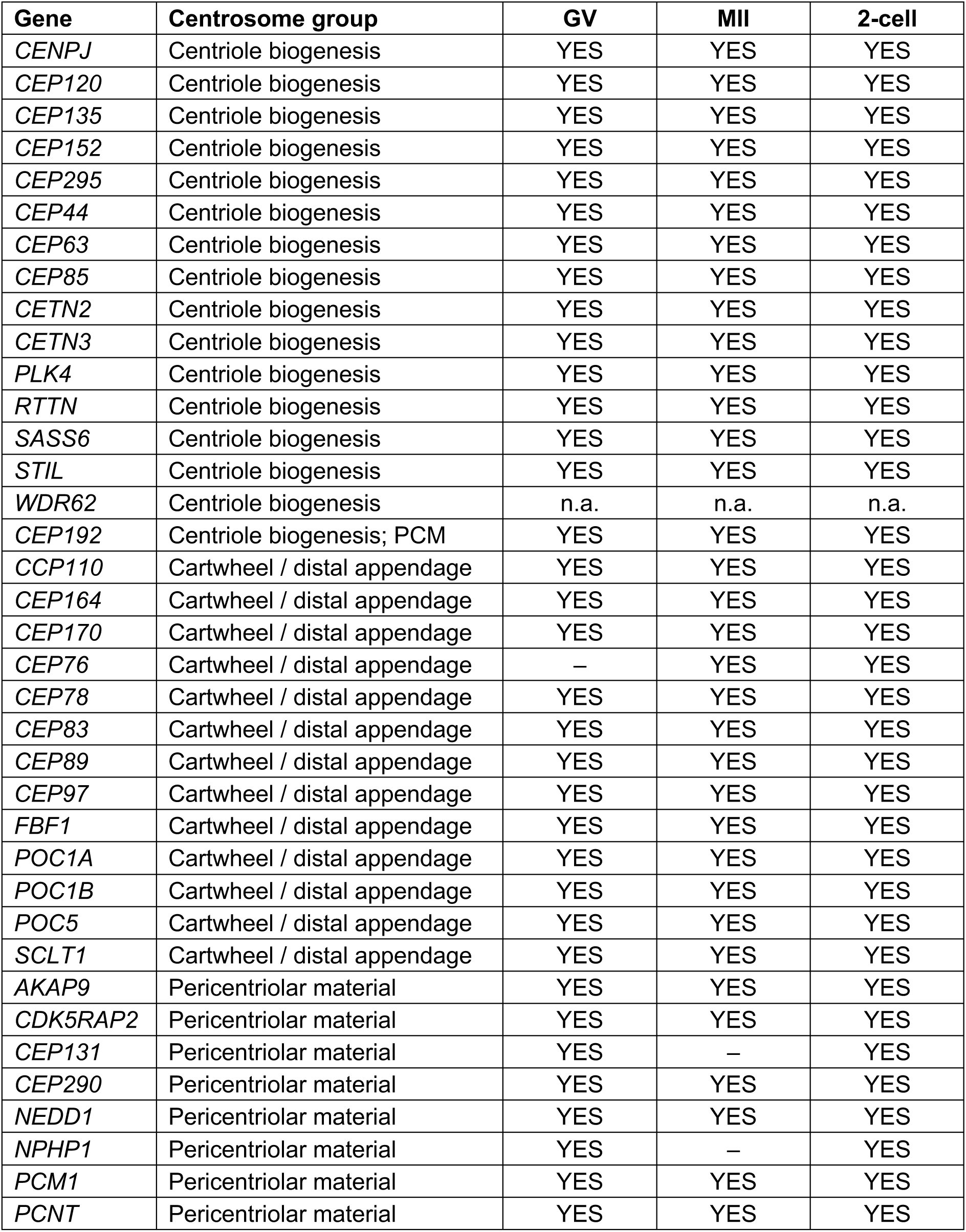
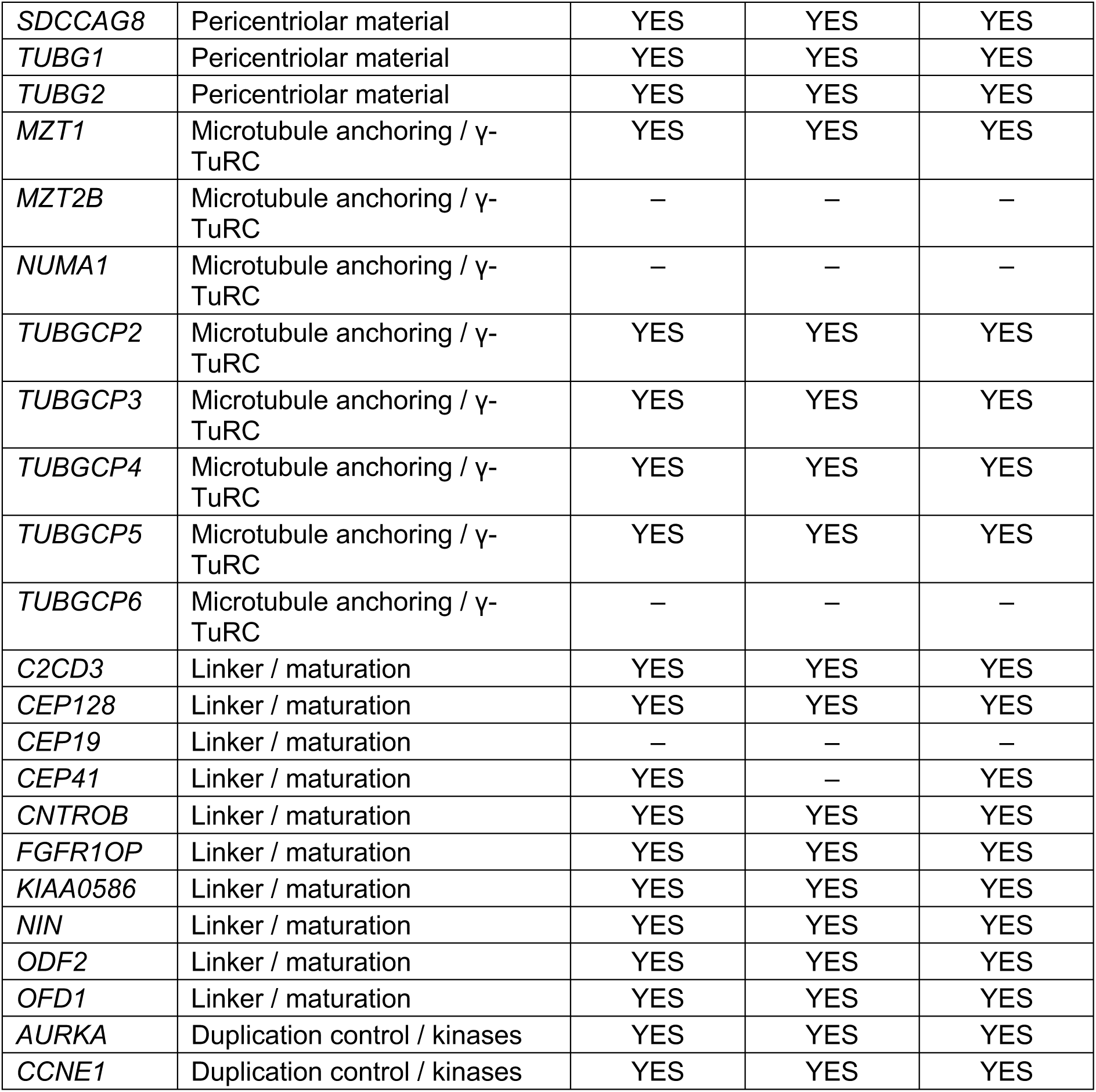
Centrosome-associated genes analysed in the bovine polysome-profiling dataset (GSE196484).

## Notes

### Competing Interest Statement

The authors have declared no competing interest.

