## Supplementary Table 1 for "Sperm-derived centrioles establish the first embryonic microtubule-organising centres in two steps"

**Supplementary Table 1. Centrosome-associated genes analysed in the bovine polysome-profiling dataset (GSE196484).**

| **Gene** | **Centrosome group** | **GV** | **MII** | **2-cell** |
| --- | --- | --- | --- | --- |
| *CENPJ* | Centriole biogenesis | YES | YES | YES |
| *CEP120* | Centriole biogenesis | YES | YES | YES |
| *CEP135* | Centriole biogenesis | YES | YES | YES |
| *CEP152* | Centriole biogenesis | YES | YES | YES |
| *CEP295* | Centriole biogenesis | YES | YES | YES |
| *CEP44* | Centriole biogenesis | YES | YES | YES |
| *CEP63* | Centriole biogenesis | YES | YES | YES |
| *CEP85* | Centriole biogenesis | YES | YES | YES |
| *CETN2* | Centriole biogenesis | YES | YES | YES |
| *CETN3* | Centriole biogenesis | YES | YES | YES |
| *PLK4* | Centriole biogenesis | YES | YES | YES |
| *RTTN* | Centriole biogenesis | YES | YES | YES |
| *SASS6* | Centriole biogenesis | YES | YES | YES |
| *STIL* | Centriole biogenesis | YES | YES | YES |
| *WDR62* | Centriole biogenesis | n.a. | n.a. | n.a. |
| *CEP192* | Centriole biogenesis; PCM | YES | YES | YES |
| *CCP110* | Cartwheel / distal appendage | YES | YES | YES |
| *CEP164* | Cartwheel / distal appendage | YES | YES | YES |
| *CEP170* | Cartwheel / distal appendage | YES | YES | YES |
| *CEP76* | Cartwheel / distal appendage | – | YES | YES |
| *CEP78* | Cartwheel / distal appendage | YES | YES | YES |
| *CEP83* | Cartwheel / distal appendage | YES | YES | YES |
| *CEP89* | Cartwheel / distal appendage | YES | YES | YES |
| *CEP97* | Cartwheel / distal appendage | YES | YES | YES |
| *FBF1* | Cartwheel / distal appendage | YES | YES | YES |
| *POC1A* | Cartwheel / distal appendage | YES | YES | YES |
| *POC1B* | Cartwheel / distal appendage | YES | YES | YES |
| *POC5* | Cartwheel / distal appendage | YES | YES | YES |
| *SCLT1* | Cartwheel / distal appendage | YES | YES | YES |
| *AKAP9* | Pericentriolar material | YES | YES | YES |
| *CDK5RAP2* | Pericentriolar material | YES | YES | YES |
| *CEP131* | Pericentriolar material | YES | – | YES |
| *CEP290* | Pericentriolar material | YES | YES | YES |
| *NEDD1* | Pericentriolar material | YES | YES | YES |
| *NPHP1* | Pericentriolar material | YES | – | YES |
| *PCM1* | Pericentriolar material | YES | YES | YES |
| *PCNT* | Pericentriolar material | YES | YES | YES |
| *SDCCAG8* | Pericentriolar material | YES | YES | YES |
| *TUBG1* | Pericentriolar material | YES | YES | YES |
| *TUBG2* | Pericentriolar material | YES | YES | YES |
| *MZT1* | Microtubule anchoring / γ-TuRC | YES | YES | YES |
| *MZT2B* | Microtubule anchoring / γ-TuRC | – | – | – |
| *NUMA1* | Microtubule anchoring / γ-TuRC | – | – | – |
| *TUBGCP2* | Microtubule anchoring / γ-TuRC | YES | YES | YES |
| *TUBGCP3* | Microtubule anchoring / γ-TuRC | YES | YES | YES |
| *TUBGCP4* | Microtubule anchoring / γ-TuRC | YES | YES | YES |
| *TUBGCP5* | Microtubule anchoring / γ-TuRC | YES | YES | YES |
| *TUBGCP6* | Microtubule anchoring / γ-TuRC | – | – | – |
| *C2CD3* | Linker / maturation | YES | YES | YES |
| *CEP128* | Linker / maturation | YES | YES | YES |
| *CEP19* | Linker / maturation | – | – | – |
| *CEP41* | Linker / maturation | YES | – | YES |
| *CNTROB* | Linker / maturation | YES | YES | YES |
| *FGFR1OP* | Linker / maturation | YES | YES | YES |
| *KIAA0586* | Linker / maturation | YES | YES | YES |
| *NIN* | Linker / maturation | YES | YES | YES |
| *ODF2* | Linker / maturation | YES | YES | YES |
| *OFD1* | Linker / maturation | YES | YES | YES |
| *AURKA* | Duplication control / kinases | YES | YES | YES |
| *CCNE1* | Duplication control / kinases | YES | YES | YES |
| *CDK1* | Duplication control / kinases | YES | YES | YES |
| *CDK2* | Duplication control / kinases | YES | YES | YES |
| *CEP250* | Duplication control / kinases | YES | YES | YES |
| *CEP68* | Duplication control / kinases | YES | YES | YES |
| *NEK2* | Duplication control / kinases | YES | YES | YES |
| *PLK1* | Duplication control / kinases | YES | YES | YES |
